# Genome-resolved metagenomics attributes gut resistome expansion after hematopoietic cell transplantation to a narrow set of bacterial hosts

**DOI:** 10.64898/2026.12.13.773775

**Authors:** Prisca Lim, Liang Zhao, Alicia A. Sorgen, Samuel Ajulo, Lauren Hill, Amy T. Bush, Nelson J. Chao, Anthony A. Fodor, Anthony D. Sung, Tessa M. Andermann

## Abstract

Read-based resistome profiling quantifies antimicrobial resistance genes (ARGs) without identifying the organisms that carry them. We assembled metagenome-assembled genomes using 436 longitudinal stool samples from 84 adults undergoing autologous or allogeneic hematopoietic cell transplantation (HCT) at two centers, built a genome database for each patient, and profiled every sample against that patient’s own database, assigning each ARG to a microbial host genome. Taxonomic α-diversity fell after transplant and recovered after day 60, while ARG α-diversity declined only transiently; taxonomic and resistome composition shifted away from baseline, no longer differing significantly by day 90 and day 60 respectively. Patients accumulating more new gene-order pairings (“high-acquirers”) were disproportionately allogeneic recipients with longer antibiotic exposure and carried fewer taxa but a more diverse resistome relative to “low-acquirers”. Determinants enriched after intravenous vancomycin or anaerobically active β-lactam exposure were predominantly intrinsic enterococcal genes whose coverage tracked host genome coverage and expansion, together with liaR and liaS substitutions in *Enterococcus faecium* associated with daptomycin non-susceptibility. All nine liaR/liaS substitution carriers were treated at one center and eight shared a single *E. faecium* lineage at ≥ 99.71% average nucleotide identity. The exception to host-linked expansion was msr(D), spread across 11 *Streptococcus* species and co-detected with mef(A) in the same host at near-equimolar coverage, consistent with a mobile MEGA-type element. Among determinants recoverable by genome-resolved binning, post-transplant resistome changes principally reflected expansion of resistant lineages rather than movement of genes between hosts.

**IMPORTANCE:** Hematopoietic cell transplantation combines myeloablative conditioning, mucosal barrier injury, prolonged neutropenia, and near-universal antibiotic exposure. Intestinal domination by *Enterococcus* spp. or Enterobacterales is common in this setting and frequently precedes bloodstream infection with the dominating organism. Resistance in the gut reservoir is therefore clinically consequential, since empiric regimens are selected during neutropenic fever, before culture results are available. Read-based resistome profiling quantifies resistance genes but does not identify the organisms carrying them and cannot separate expansion of a resistant lineage from movement of a gene into a new host. These possibilities have different implications for surveillance, isolation, and antibiotic selection. We applied genome-resolved metagenomics to assign each resistance gene to its host genome across the transplant course and found that resistance genes and the organisms carrying them expanded together, indicating that selection acts on the host lineage rather than on the gene itself.

## Introduction

Antimicrobial resistance was associated with an estimated 4.95 million deaths worldwide in 2019 and directly responsible for 1.27 million(1); analyses covering 1990–2021 forecast a continued sharp rise through 2050(2). The human intestinal tract is one of the principal reservoirs in which resistance determinants persist and are exchanged(3). Across geographically and demographically diverse populations, the most clinically consequential determinants, including carbapenemases and extended-spectrum cephalosporinases, are often confined to a narrow set of bacterial lineages even when carried on mobilizable plasmids(3). Under antimicrobial pressure, these lineages expand in relative abundance to often dominate the gut microbiome(4, 5).

Immunocompromised patients are the most vulnerable to gut domination by potential pathogens, through immunosuppression, extensive antibiotic use, and greater colonization with multidrug-resistant organisms(4, 7, 8). Domination by a single taxon frequently involves *Enterococcus* spp. or Enterobacterales and often precedes bloodstream infection with that organism(4–6); this is especially true after hematopoietic cell transplantation (HCT). Broad-spectrum anti-anaerobic exposure during HCT is associated with increased graft-versus-host disease (GVHD)-related mortality(9), and with enterococcal expansion aggravating GVHD through a lactose-dependent mechanism(10). HCT recipients are therefore a population in which resistance is clinically consequential and in which its ecological determinants play out at accelerated speed under unusually intense selection.

How the resistome itself is structured across this transition is less clear. The largest study in this population to date profiled 577 fecal samples from 233 antibiotic-treated transplant recipients and showed that broad-spectrum β-lactams drive both microbiome disruption and resistome enrichment, with the enterococcal vanA determinant correlating with most antibiotics examined (11). Comparable resistome plasticity has been reported in pediatric transplant cohorts (12). Both map short reads to a resistance gene reference and quantify gene abundance directly. Such methods can establish that a gene became more abundant but cannot localize it or distinguish acquisition of a new organism from expansion of a resident one or amplification of a mobile element within a strain already present — events with different implications for stewardship and infection control. In contrast, assembling metagenome-assembled genomes (MAGs) and mapping longitudinal samples back to a patient-specific reference localizes resistance genes to their taxa, but can undercount horizontal gene-transfer events(13, 14). Proximity-ligation methods such as Hi-C detect physical linkage between a gene and a host chromosome at a single timepoint(15) but require intensive bespoke library preparation and may overcount transfer events.

Here we apply genome-resolved, strain-level metagenomics to 436 longitudinal stool samples from 84 adults undergoing autologous or allogeneic HCT at two transplantation centers (Duke University and the University of North Carolina at Chapel Hill). To our knowledge, this is the largest genome-resolved analysis of the gut resistome in adult HCT recipients, and it differs from earlier work in building a dereplicated genome database for every patient rather than mapping all samples to a shared catalog. By profiling patients’ MAGs over time, we assign every determinant to a host genome and follow the resulting gene–taxon pairings across the transplant course, asking whether antibiotic administration changes antimicrobial resistance gene (ARG) abundance within specific taxa and whether ARG acquisition is associated with antibiotic type or transplant type.

## Results

### A two-center longitudinal HCT cohort receives nearly universal antibiotic exposure

To characterize taxonomic and resistome dynamics in the gut microbiome of HCT recipients, we used MAG-based profiling: metagenome-assembled genomes (MAGs) recovered from short-read (Illumina) sequencing. Rather than mapping reads to a fixed reference catalog of resistance genes, we assembled and binned each sample, dereplicated the resulting genomes within each patient to build a patient-specific genome database, and then mapped every sample from that patient back against their own database. Each retained ARG is annotated on a contig belonging to a binned genome, so every gene carries a taxonomic assignment and gene- and genome-level coverage are measured on the same reads in the same sample, letting us ask whether a change in gene abundance is accompanied by a change in its host. We used 436 stool samples collected at regular intervals before and after HCT from 84 patients at Duke University (n=28) and the University of North Carolina at Chapel Hill (UNC; n=56), limited to 100 days before and 400 days after transplant (**Figure 1A, B**).

**Figure 1.**
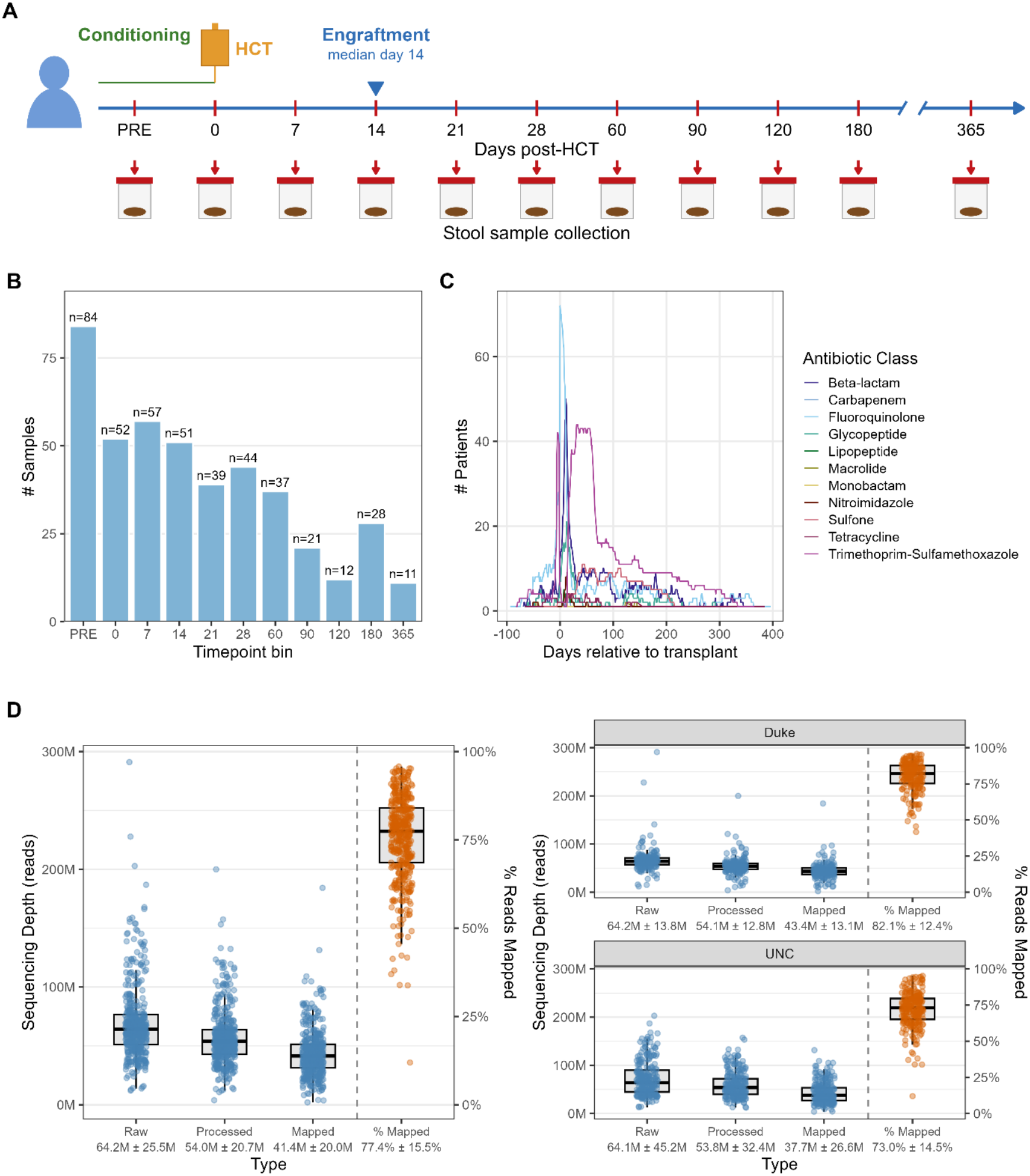
Cohort design, sampling schedule, antibiotic exposure and sequencing yield. **(A)** Target stool sampling schedule relative to the day of HCT (day 0): pre-transplant (PRE) and days 0, 7, 14, 21, 28, 60, 90, 120, 180 and 365. Conditioning precedes day 0; the triangle marks the cohort median day of engraftment (day 14). **(B)** Number of stool samples contributed to each timepoint bin after binning by collection day relative to transplant (436 samples from 84 patients; n above each bar). **(C)** Number of patients receiving each class of antibiotic on each day relative to transplant, colored by class. **(D)** Sequencing and mapping yield per sample, shown for all samples combined (left) and stratified by center (right). Categories are, from left to right, raw reads; reads retained after deduplication, quality and adapter trimming and removal of human-mapping reads (Processed); reads mapping to the corresponding patient-specific genome database (Mapped); and the percentage of processed reads mapped (right-hand axis). Boxes show median and IQR with whiskers extending to 1.5 × IQR; points are individual samples. Summary values beneath each category are median ± IQR.

UNC patients were older than Duke patients (median 64 vs 56, p=0.043), more often received autologous transplant (39/56, 70%, versus 21/28, 75%, allogeneic at Duke; p < 0.001), engrafted earlier (median day 12 vs 22, p < 0.001) and contributed fewer stool samples (median 4 vs 8 per patient, p < 0.001; **Table 1, Supplementary Figure S1**). For this reason, cohort was included as a fixed effect in every linear mixed-effects model of gene coverage, and between-group comparisons were repeated within each center (**Supplementary Figures S5-S7**; see **Methods**). Across both cohorts, fluoroquinolones were the most commonly administered class of antibiotics (78 patients, 92.9%), predominantly within the first 2 weeks of transplant (**Figure 1C, Supplementary Figure S4A**). Other common antibiotics included non-carbapenem β-lactams (n=77, 91.7%) and trimethoprim-sulfamethoxazole (n=71, 84.5%).

**Table 1.** Clinical and transplant characteristics of the study cohort, overall and by center. Continuous variables are summarized as median (interquartile range, IQR) and categorical variables as n (%). P-values compare Duke and UNC: † Wilcoxon rank-sum test; ‡ Pearson’s chi-squared test; § Fisher’s exact test. Abbreviations: ALL, acute lymphoblastic leukemia; AML, acute myeloid leukemia; HCT, hematopoietic cell transplantation; HL, Hodgkin lymphoma; MDS/MF, myelodysplastic syndrome/myelofibrosis; MM, multiple myeloma; NHL, non-Hodgkin lymphoma; RIC, reduced-intensity conditioning.

|  |  | **Cohort** |  |  |
| **Characteristic** | **Overall<br>(N = 84)** | **Duke<br>(N = 28)** | **UNC<br>(N = 56)** | **p-value** |
|---|---|---|---|---|
| **Age, years, median (IQR)** | 61 (49–68) | 56 (40–66) | 64 (56–69) | 0.043† |
| **Sex, n (%)** |  |  |  | 0.69‡ |
| Male | 50 (60%) | 18 (64%) | 32 (57%) |  |
| Female | 34 (40%) | 10 (36%) | 24 (43%) |  |
| **HCT type, n (%)** |  |  |  | <0.001‡ |
| Autologous | 46 (55%) | 7 (25%) | 39 (70%) |  |
| Allogeneic | 38 (45%) | 21 (75%) | 17 (30%) |  |
| **Malignancy, n (%)** |  |  |  | 0.014§ |
| MM | 27 (32%) | 4 (14%) | 23 (41%) |  |
| AML | 15 (18%) | 10 (36%) | 5 (8.9%) |  |
| NHL | 12 (14%) | 3 (11%) | 9 (16%) |  |
| MDS/MF | 14 (17%) | 6 (21%) | 8 (14%) |  |
| HL | 6 (7.1%) | 1 (3.6%) | 5 (8.9%) |  |
| ALL | 5 (6.0%) | 3 (11%) | 2 (3.6%) |  |
| Other | 5 (6.0%) | 1 (3.6%) | 4 (7.1%) |  |
| **Stem cell source, n (%)** |  |  |  | 0.11§ |
| Peripheral blood stem cells (PBSC) | 80 (95%) | 25 (89%) | 55 (98%) |  |
| Bone marrow (BM) | 3 (3.6%) | 2 (7.1%) | 1 (1.8%) |  |
| Umbilical cord blood | 1 (1.2%) | 1 (3.6%) | 0 (0%) |  |
| **Conditioning intensity, n (%)** |  |  |  | 0.80‡ |
| Myeloablative | 60 (71%) | 21 (75%) | 39 (70%) |  |
| Non-myeloablative/RIC | 24 (29%) | 7 (25%) | 17 (30%) |  |
| **Day of engraftment, median (IQR)** | 14 (12–18) | 22 (17–27) | 12 (11–15) | <0.001† |
|  | 15 (39%) | 6 (29%) | 9 (53%) | 0.19§ |
| **Stool samples per patient, median (IQR)** | 5 (3–7) | 8 (6–9) | 4 (3–5) | <0.001† |
| **Total stool samples, n** | 436 | 205 | 231 |  |

### Transplant disrupts both microbiome and resistome, with the resistome returning toward baseline sooner

We next tracked antimicrobial resistance genes (ARGs) within specific taxa over time, linking each ARG to the genome on which it was assembled. After genome- and gene-level breadth filtering, 416 samples contributed taxonomic profiles and 413 contributed resistome profiles (**Figure 2A, D**). Samples yielded a median of 64.2 million raw reads and 54.0 million reads after removal of duplicates, low-quality bases and human reads, of which a median of 77.4% mapped to the patient’s own genome database (**Figure 1D**). Community composition was dominated by the orders Lachnospirales, Bacteroidales and Lactobacillales (**Figure 2A; Supplementary Figure S2**). Most detected ARGs conferred resistance to tetracyclines, glycopeptides, β-lactams, or multiple classes (**Figure 2D**).

**Figure 2.**
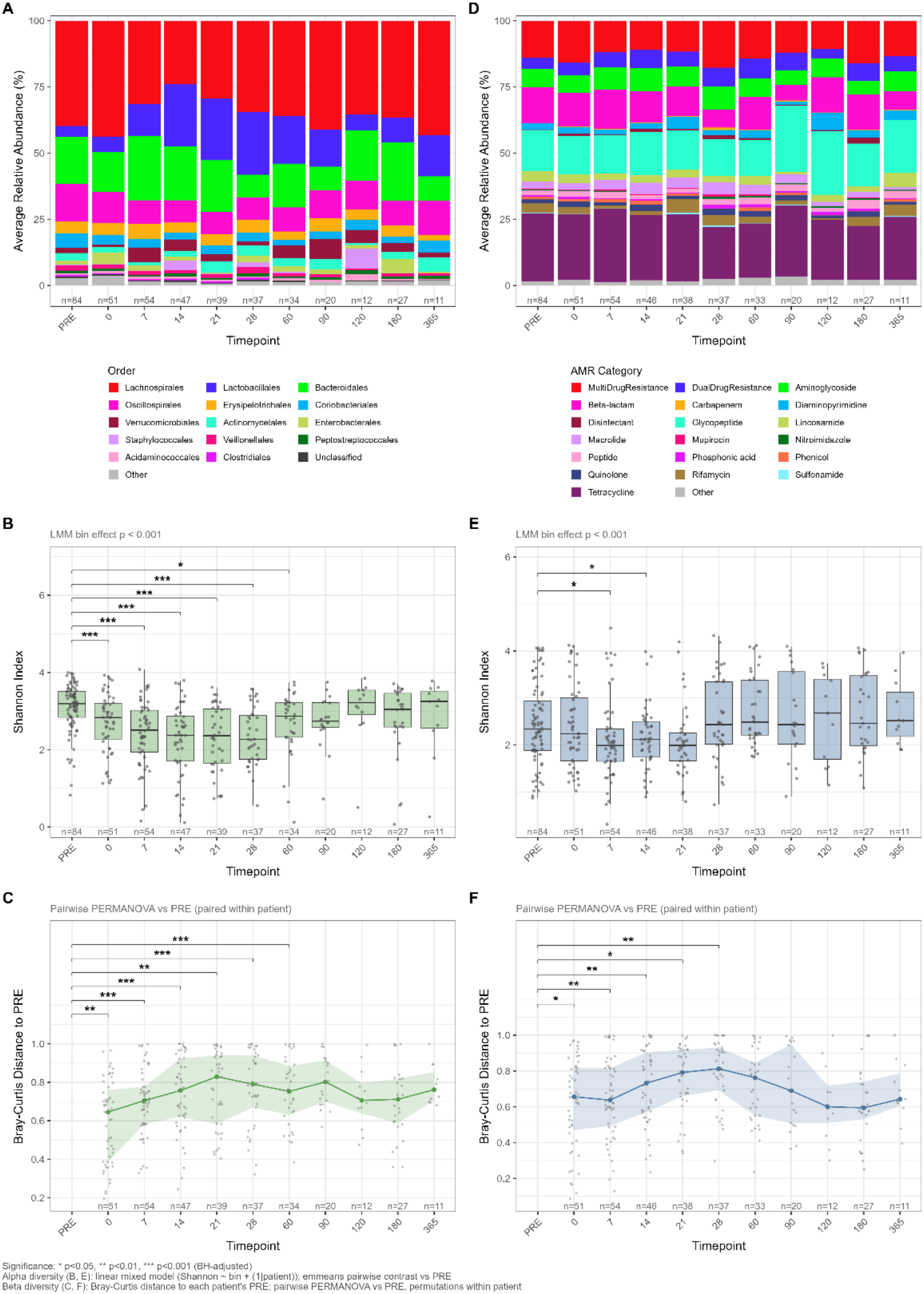
Taxonomic and resistome composition and diversity across the transplant course. Samples are binned by collection day relative to transplant; n beneath each panel is the number of samples in that bin. Panels A–C show the taxonomic profile (416 samples) and D–F the resistome profile (413 samples). (A) Mean relative abundance of bacterial orders per bin; metagenome-assembled genomes (MAGs) without an order-level GTDB assignment are shown as Unclassified and the remaining orders pooled as Other. (B) Shannon diversity of order-level profiles. Boxes show median and IQR, whiskers 1.5 × IQR, and points are individual samples. The effect of timepoint bin was tested by likelihood-ratio test of a linear mixed-effects model (Shannon ∼ bin + (1|patient)) against an intercept-only model (annotation above panel); brackets are estimated marginal mean contrasts of each bin against the pre-HCT sample (“PRE”). (C) Bray–Curtis dissimilarity between each post-transplant sample and that patient’s PRE sample; the line is the bin median and the band the IQR. Bins were compared with PRE by pairwise PERMANOVA restricted to patients sampled at both timepoints, permuting within patients. (D–F) Corresponding resistome panels: (D) mean relative abundance of antimicrobial resistance gene (ARG) categories, (E) Shannon diversity of ARG profiles, and (F) Bray–Curtis dissimilarity of ARG profiles from each patient’s PRE sample. All p-values are Benjamini–Hochberg adjusted; brackets mark bins differing from PRE (* p < 0.05, ** p < 0.01, *** p < 0.001). Taxonomic diversity and composition differed from PRE through day 60, resistome composition through day 28, and ARG diversity only at days 7 and 14.

Taxonomic α-diversity decreased after transplant and recovered gradually after engraftment (defined as absolute neutrophil count ≥ 500 cells/mm³), with samples no longer significantly different from PRE after D60 (**Figure 2B**). Taxonomic β-diversity, measured as Bray–Curtis dissimilarity from each patient’s own pre-transplant baseline, differed significantly from PRE from D0 through D60 (pairwise PERMANOVA), although dissimilarity remained high throughout the first year (median ∼0.7–0.8), indicating incomplete recovery (**Figure 2C**). Resistome diversity differed: ARG α-diversity decreased only modestly and transiently at D7 and D14 (**Figure 2E**); resistome composition shifted earlier and recovered sooner, differing significantly from PRE only from D0 through D28 and no longer from D60 onward (**Figure 2F**). Fewer patients contributed samples at later timepoints, so the loss of significance from D60 onward reflects falling statistical power as much as convergence, and the persistently high within-patient dissimilarity argues against complete recovery.

### MAG-based gene–order acquisition is enriched in allogeneic recipients and is followed by post-engraftment expansion of the resistome

Patients acquired a median of 6.5 new gene-host pairings per 100M processed reads (**Supplementary Figure S3A**) with a range of 0 to 58 per 100M processed reads; patients were subsequently divided at the median into ‘high’ and ‘low’ acquisition groups. High-acquirers predominantly underwent allogeneic transplant (n = 27, 64.3%) while low-acquirers were mostly autologous (n = 31, 73.8%; p < 0.001; **Figure 3A**). This may reflect greater antibiotic exposure among allogeneic recipients, whose immunosuppression and delayed immune reconstitution raise infection risk. Exposure to individual antibiotic classes (binary yes/no) was largely similar between groups; glycopeptides were the only class that differed (66.7% vs 31% of high- and low-acquirers, respectively, adjusted p = 0.023; **Figure 3B**). Differences were more pronounced for cumulative duration of exposure, the total days on which an agent of that class was given (**Figure 3C**). High-acquirers received β-lactams (mean 40.7 vs 16.3 days, adjusted p = 0.002) and fluoroquinolones (mean 44.6 vs 25.0 days, adjusted p = 0.035) for longer durations than low-acquirers. Glycopeptides differed in both respects: more high-acquirers were exposed, and cumulative days of glycopeptide exposure were also greater in that group (adjusted p = 0.011).

**Figure 3.**
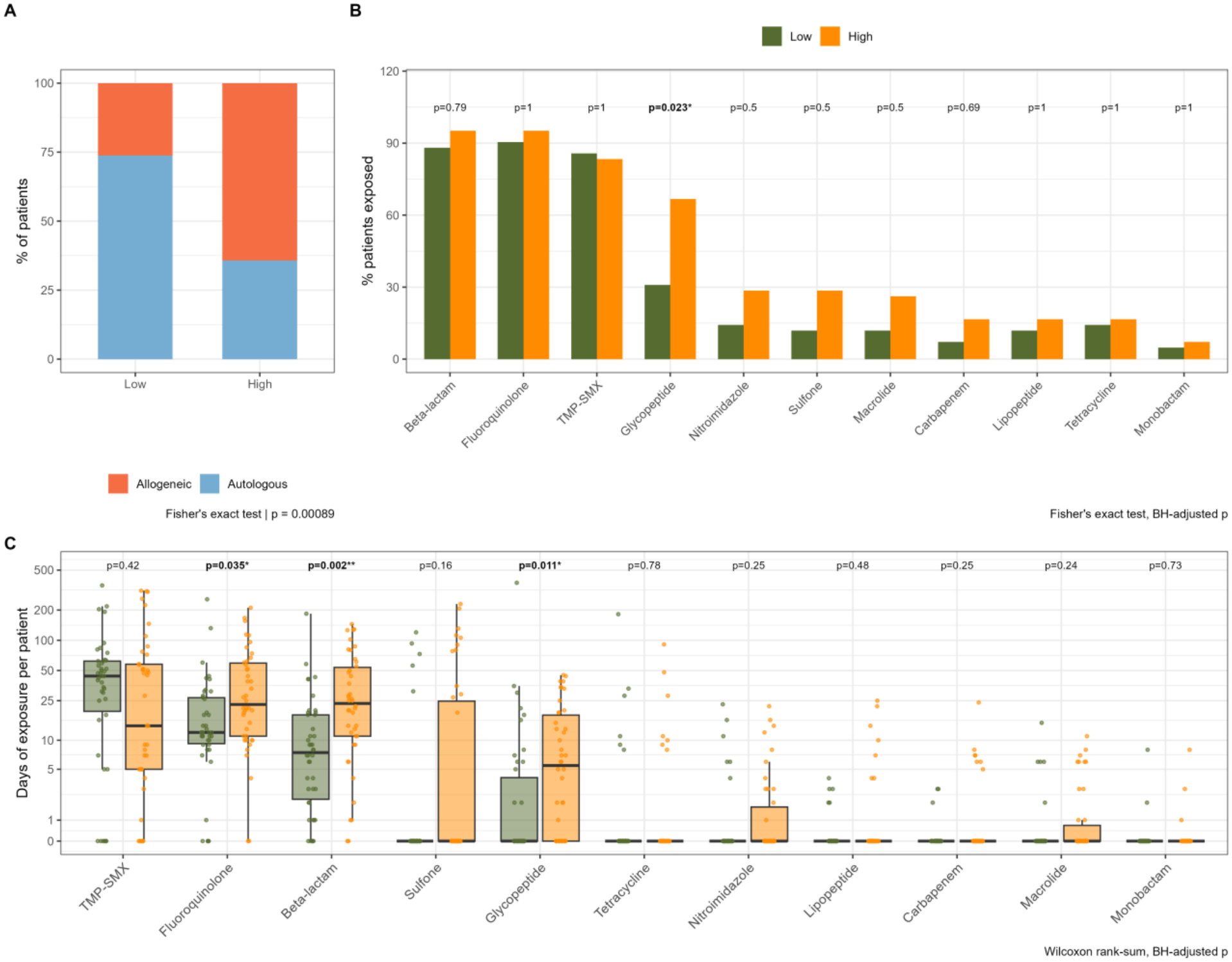
Comparison of clinical metadata between “High” and “Low” acquisition patient subsets. Acquisition was scored at the order level: a gene-order pairing was counted as acquired if it was absent from a patient’s pre-transplant (PRE) sample and detected in any later sample, counting only the first detection. Each patient’s acquisition rate was the number of such events normalized to total processed reads, and patients were divided at the cohort median of 6.5 events per 100M processed reads into high (n = 42) and low (n = 42) acquirers (**Supplementary Figure S3A**). (A) HCT type by subset. (B) Percentage of patients exposed to each antibiotic class in each subset, scored as any exposure versus none. (C) Cumulative days of exposure per patient for each class, the total days on which any agent of that class was given, with unexposed patients contributing zero days. A and B were compared by Fisher’s exact test and C by Wilcoxon rank-sum test, both with Benjamini-Hochberg adjustment across classes. TMP-SMX, trimethoprim-sulfamethoxazole.

Because allogeneic transplants predominated at Duke and autologous transplants at UNC, acquisition group was unevenly distributed across centers: 21 of 28 Duke patients (75%) were high-acquirers versus 21 of 56 at UNC (37.5%; odds ratio 5.0, p = 0.002, Fisher’s exact test), so center and transplant type are partially collinear. Within each center the transplant-type association kept its direction but reached significance only at Duke (18/21 of high- versus 3/7 of low-acquirers allogeneic, p = 0.043; UNC 9/21 versus 8/35, p = 0.14; **Supplementary Figure S5A, D**). No antibiotic class differed in prevalence or cumulative duration within either cohort after BH adjustment (**Supplementary Figure S5B, C, E, F**); the β-lactam duration difference was marginal and concordant at both sites (Duke p = 0.093; UNC p = 0.096), whereas the pooled glycopeptide prevalence difference was driven by UNC (adjusted p = 0.18), with both groups exposed equally at Duke (adjusted p = 1).

Taxonomic Shannon diversity (**Figure 4A**) and richness (**Figure 4B**) followed similar trajectories in both groups, with the expected peri-transplant decline and recovery, and did not differ significantly over time (group × time: Shannon p = 0.35; richness p = 0.11). High-acquirers nevertheless reached a deeper nadir and remained below baseline through day 365, resulting in significantly lower overall diversity (group effect: Shannon p < 0.001; richness p = 0.009). Resistome diversity showed the opposite pattern: after a shared nadir during neutropenia, when antibiotic exposure is greatest: the groups diverged shortly after engraftment (median day 14). ARG Shannon diversity (**Figure 4C**) and richness (**Figure 4D**) rose sharply in high-acquirers over the following weeks and then plateaued at an elevated level, whereas low-acquirers recovered only modestly. High-acquirers had significantly higher ARG diversity overall (group effect: Shannon p = 0.025; richness p = 0.026), and the groups’ resistome Shannon trajectories differed significantly over time (group × time p = 0.043; richness p = 0.077). Within each center the trajectories were directionally consistent with the pooled analysis (i.e., lower taxonomic and higher resistome diversity among high-acquirers) (**Supplementary Figure S6**). This post-engraftment expansion is consistent with a delayed, persistent resistome response to peri-transplant antibiotic selection.

**Figure 4.**
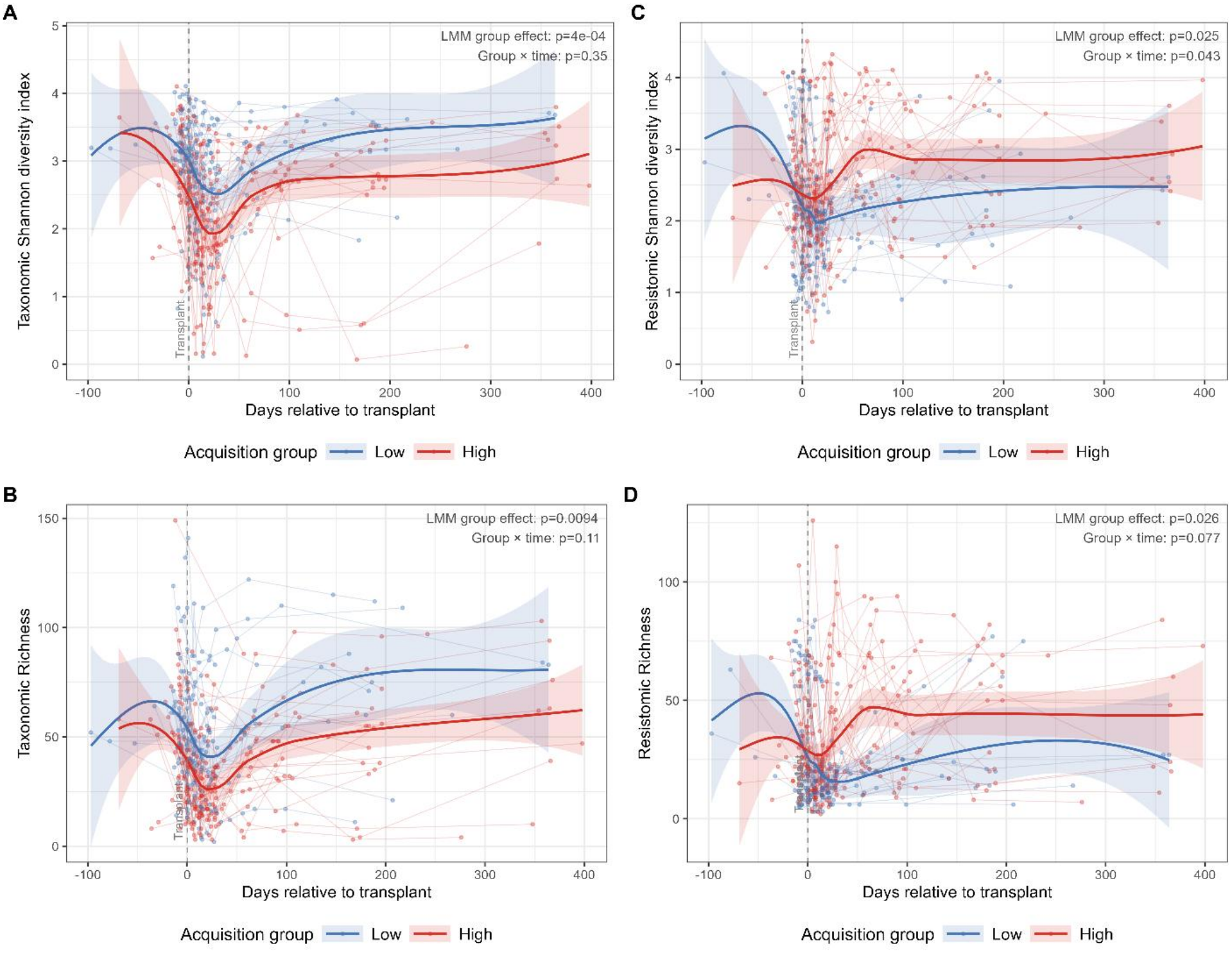
Microbiome and resistome composition and diversity dynamics between “High” and “Low” acquisition patient subsets. A) Taxonomic Shannon diversity over time by patient acquisition subsets. Thin lines show individual patient trajectories; bold lines show loess-smoothed trends per group, with shaded 95% confidence bands. B) Taxonomic richness over time by acquisition subset. C) Resistome Shannon diversity and D) resistome richness, plotted as in A and B. Group and group × time effects were tested by linear mixed-effects models with a random intercept per patient.

### Intravenous vancomycin and broad-spectrum β-lactam exposure select for enterococcal resistance determinants carried by expanding hosts

Next, we asked whether specific antibiotic exposures were associated with ARG gene-order acquisition events (in which the unit of analysis was the gene within a particular phylogenetic order). We focused on intravenous (IV) vancomycin, anaerobically active β-lactams (piperacillin–tazobactam and carbapenems) and on cefepime, the three exposures with adequate power to detect group differences (**Supplementary Figure S4B**). The remaining non-carbapenem β-lactams with limited anti-anaerobic activity were given to nearly every patient, leaving too few unexposed for a separate comparison (**Supplementary Figure S4A**). Cefepime exposure was not associated with acquisition of any gene-order unit after Benjamini-Hochberg adjustment (data not shown).

Although IV vancomycin is not conventionally regarded as a major driver of gut microbiome disruption given its systemic route of administration and poor gastrointestinal penetration(7, 13), exposed patients acquired 10 gene-order pairings significantly more often than unexposed patients (adjusted p < 0.05; **Figure 5A**), together with the liaR and liaS substitutions described below. Coverage of the enriched ARGs was predominantly attributed to *Enterococcus* spp., particularly *E. faecium* (**Figure 5C, D**); *E. gallinarum* and *E. casseliflavus* contributed four of the five vanC operon genes (vanC, vanR-C, vanS-C, vanXY-C), with vanT-C recovered from *E. gallinarum* alone; all five are chromosomal and species-specific rather than acquired(14, 15). The remaining Lactobacillales determinants aac(6’)-I, efmA, efrA and msr(C) are likewise intrinsic to enterococci (16, 17)and were carried predominantly by *E. faecium*, with efrA also in *E. faecalis*, *E. lactis* and *E. gallinarum,* and aac(6’)-I in *E. lactis* (**Figure 5E**)(18, 19). The single exception was vanR-I, assigned to Lachnospirales and carried by the commensal genera *Faecalimonas*, *Marvinbryantia* and *Scatomonas*. Repeating the gene-level enrichment analysis within each center preserved the direction of these associations, with positive odds ratios in both cohorts for the vanC operon genes, efmA, msr(C), efrA and aac(6’)-I (**Supplementary Figure S7**).

**Figure 5.**
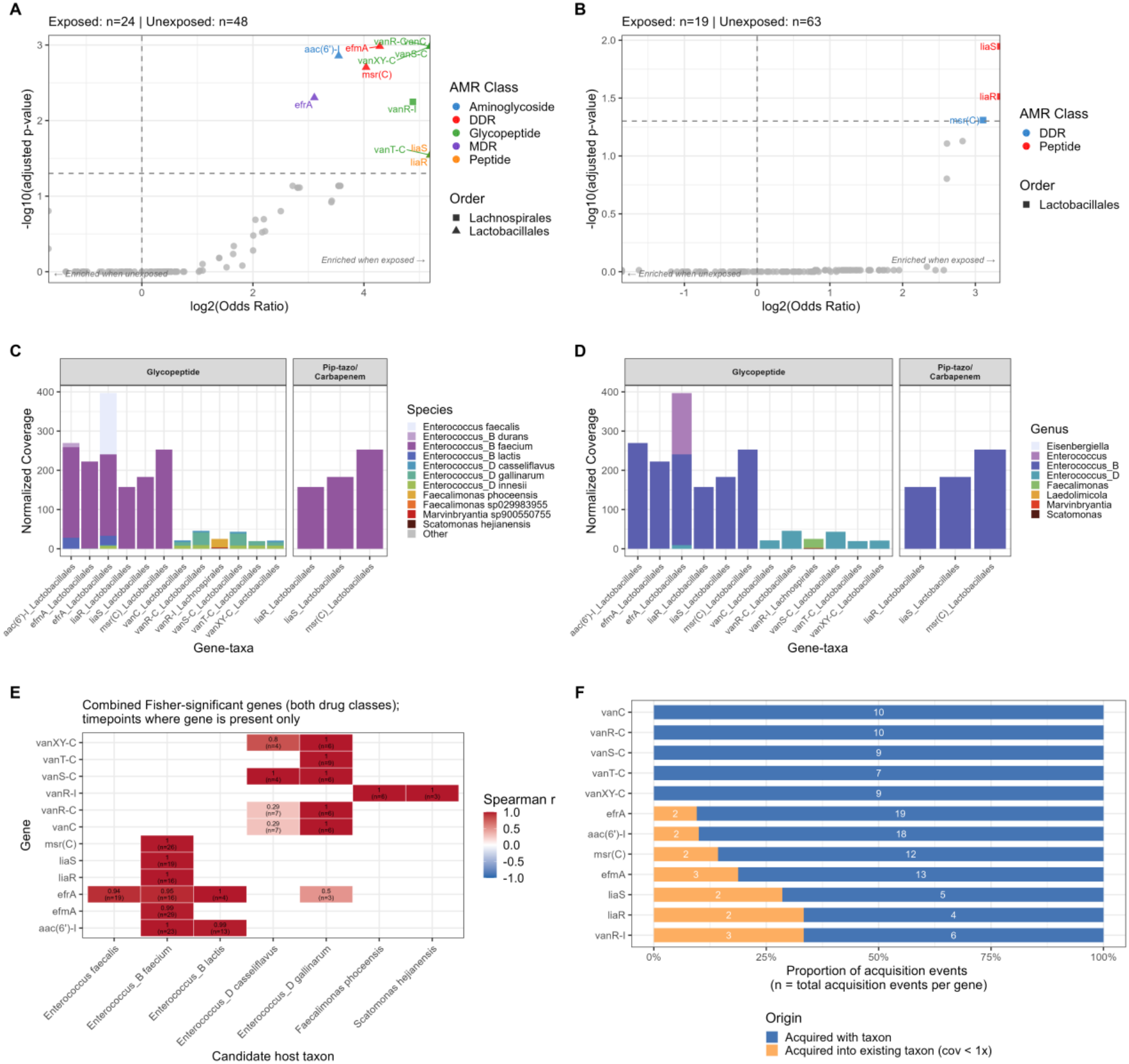
Effect of antibiotic exposure on gene acquisition events. (A) Volcano plot of gene-order acquisition events after intravenous (IV) vancomycin exposure (24 exposed versus 48 unexposed patients), tested by Fisher’s exact test for each gene-order pairing. Each point is one pairing; pairings reaching a Benjamini-Hochberg adjusted p < 0.05 are labelled and coloured by AMR class, and positive log2 odds ratios indicate enrichment among exposed patients. Only pairings with at least 5 acquisition events across the cohort were tested. (B) As in A, after piperacillin–tazobactam or carbapenem exposure (19 exposed versus 63 unexposed). (C, D) Stacked normalized coverage of the species (C) and genera (D) carrying the pairings that reached significance in A and B, faceted by exposure group. (E) Spearman correlation between gene coverage and host-taxon MAG coverage for the 21 gene-species pairings among the 12 ARGs enriched in A or B; n is the number of stool samples contributing to each correlation. Eighteen pairings reached ρ ≥ 0.77. (F) Timing of gene acquisition relative to first detection of the host taxon, across 138 acquisition events. In 122, the gene and its host taxon were first detected in the same sample (blue); in the remaining 16 the host taxon had been detected earlier (orange), in every case at normalized MAG coverage below 1×. Host-taxon coverage at and before acquisition is shown in **Supplementary Figure S8**.

Exposure to piperacillin–tazobactam or carbapenems produced fewer significant gene-order pairings. Only three determinants were enriched after Benjamini-Hochberg adjustment: msr(C) and the *E. faecium* liaR and liaS substitutions, and all three were also enriched after IV vancomycin, so no determinant was specific to anaerobically active β-lactam exposure (**Figure 5B**). Within each center, liaS and msr(C) retained significance at Duke after piperacillin–tazobactam or carbapenem exposure; no determinant was significant at UNC (**Supplementary Figure S7**).

### Daptomycin non-susceptibility substitutions are carried by a near-clonal *E. faecium* lineage at a single center

IV vancomycin-exposed patients acquired an *E. faecium* liaR allele carrying the LiaR W73C substitution, which RGI annotates as associated with daptomycin non-susceptibility (5 of 24 exposed vs 0 of 48 unexposed; **Figure 5A, C**). Patients exposed to piperacillin–tazobactam or carbapenems were more likely to acquire an *E. faecium* liaS variant, also associated with daptomycin non-susceptibility (LiaS T120A in five patients and E192G in one; 6 of 19 exposed vs 0 of 63 unexposed; **Figure 5B, C**). Each substitution was nonetheless enriched after both exposures: liaS also after IV vancomycin and liaR also after piperacillin–tazobactam or carbapenem exposure. Nine patients carried one or both substitutions across the cohort, all at Duke: eight carried LiaR W73C, eight a LiaS variant (seven T120A, one E192G), and seven carried both substitutions on the same *E. faecium* genome (**Supplementary Table S1**). Five of the eight LiaR W73C carriers and six of the eight liaS-variant carriers are counted as acquirers; the rest either carried the variant prior to HCT (“PRE”), were exposed before the PRE sample, or had the variant first detected outside the 100-day follow-up window. Eight of the nine received both antibiotic groups. A variant-carrying *E. faecium* was detected before or at the start of daptomycin exposure in all four carriers who later received it, consistent with colonization by a lineage already harboring these substitutions. Because all nine were enrolled at one center and seven shared the same W73C/T120A substitution pair, we compared the carrier genomes directly. Eight of the nine fell within a single lineage at 99.71% average nucleotide identity (ANI) or above (**Supplementary Figure S9**); the ninth, the only carrier of LiaS E192G and the only one without LiaR W73C, sat apart at 98.2-98.4%. Eleven pairs within the lineage were indistinguishable at the resolution of ANI (≥99.94%), five of them at 100.00%. These genomes came from transplants spanning just over two years, and ten of the eleven pairs had no overlapping inpatient stay; in the closest pair, one patient was discharged six days before the other was admitted. The three longest periods of simultaneous admission among carriers (92, 51 and 22 days) were all between patients whose genomes differed (ANI 99.84-99.86%), and ANI did not track days of shared admission across the 36 carrier pairs (Spearman ρ = 0.01, p = 0.94).

### Antibiotic-associated changes in gene coverage follow host genome coverage

We asked whether ARG acquisition was mediated by acquisition of new organisms or new gene-species pairings(**Figure 5A-D**). Of the 21 gene-species pairings tested among the 12 ARGs significantly enriched after IV vancomycin, after piperacillin–tazobactam or carbapenem exposure, or after both (**Figure 5A, B**), 18 showed strong correlation between gene coverage and host genome coverage (Spearman ρ ≥ 0.77; **Figure 5E**). The three pairings that did not track their host were vanC and vanR-C in *E. casseliflavus* (ρ = 0.29 for both) and efrA in *E. gallinarum* (ρ = 0.5, n = 3; **Figure 5E**). We then asked whether each gene first appeared together with its host taxon or was acquired into a taxon already established in that patient. In 122 of 138 acquisition events the gene was first detected in the same sample in which its host became quantifiable, with host-taxon coverage at acquisition spanning ∼0.05× to ∼30× (**Figure 5F**, **Supplementary Figure S8**). In the remaining 16 events, the host taxon had been detected earlier, but always below 1× (**Figure 5F**), and in every case the highest host coverage in any preceding sample was below 0.1×, more than an order of magnitude under the threshold required for gene-level detection (**Supplementary Figure S8**). A gene carried by a genome at that coverage could not have been detected, so these events more likely reflect carriage below the detection limit than delayed acquisition into an established population.

### Among genes already detected, coverage rises with cumulative antibiotic exposure in step with host genomes, with one notable exception likely due to horizontal gene transfer

In addition to investigating ARG acquisition above, we asked how cumulative antibiotic exposure impacted the abundance of pre-existing ARGs over the transplant course. We modeled gene-order coverage as a function of cumulative antibiotic exposure, restricted to genes already carried before transplant. Three gene-order combinations reached significance in linear mixed models across three of the four antibiotic exposure windows (7, 14, 30, 60 days; see **Methods**): efrA and aac(6’)-I in Lactobacillales increased with β-lactam exposure in the 7- and 14-day windows, and msr(D) increased with nitroimidazole exposure in the 60-day window (**Figure 6A**). *Enterococcus spp.* were the principal carriers of efrA and aac(6’)-I and *Streptococcus spp.* were the primary carriers of msr(D). Coverage of efrA and aac(6’)-I tracked that of their host genomes closely (ρ 0.77–0.99; **Figure 6B**). msr(D), by contrast, was observed across 11 *Streptococcus* spp. and its coverage did not correlate strongly with any single species. This suggests the gene is distributed across multiple streptococcal hosts rather than carried by one dominant species. As msr(D) often occurs with mef(A) in the macrolide efflux genetic assembly (MEGA) cassette(21), we compared coverage of both genes (**Figure 6C**); across all 184 samples the two were moderately correlated (Spearman ρ = 0.53, p = 1.4 × 10⁻¹⁴). Where both were detected, they were assigned to the same host taxon in 112 of 118 samples (95%), with near-equimolar coverage (median msr(D):mef(A) ratio 0.96; 88% within two-fold of 1:1). mef(A) was co-detected in 118 of 136 msr(D)-positive samples (87%), so msr(D) was rarely detected without mef(A), whereas 48 of 166 mef(A)-positive samples lacked msr(D). These patterns are potentially consistent with carriage on a common MEGA-type element and are consistent with horizontal gene transfer of the MEGA element across related species.

**Figure 6.**
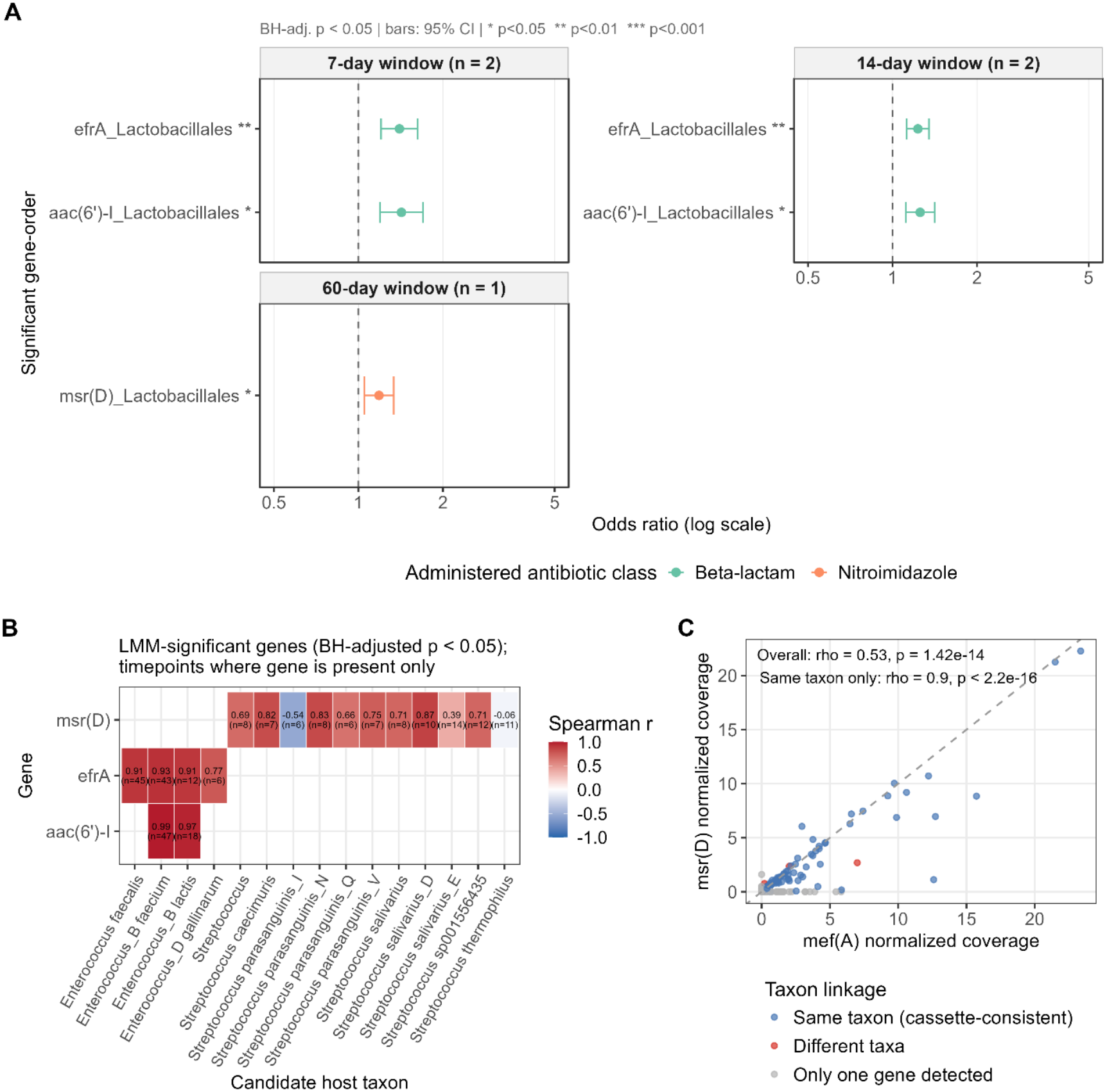
Change in gene-taxa coverage under antibiotic exposure. Coverage was modelled with linear mixed-effects models (nlme::lme, REML) fit separately for each gene-order combination and antibiotic exposure window preceding the sample. Exposure was quantified as the number of days of administration falling within a 7-, 14-, 30- or 60-day window before each sample, so estimates describe the change in coverage per additional day of exposure among genes a patient already carried pre-HCT. The outcome was log-transformed normalized coverage, restricted to combinations present in the patient’s pre-transplant sample and to the samples in which that gene was detected; antibiotic exposure duration, sample day, clinical group and cohort were fixed effects and patient a random intercept. (A) Forest plots of the gene-order combinations reaching a Benjamini-Hochberg adjusted p < 0.05, shown by window; bars are 95% confidence intervals and colour indicates the antibiotic class driving the change. No combination was significant in the 30-day window. (B) Spearman correlation between gene coverage and host-taxon MAG coverage for those significant genes, restricted to timepoints at which the gene was detected; n is the number of stool samples per candidate host taxon. (C) Normalized coverage of msr(D) against mef(A), used to assess co-carriage on the macrolide efflux genetic assembly (MEGA) cassette. The dashed line is the 1:1 identity line, points are coloured by whether both genes were assigned to the same taxon, and annotations give Spearman correlations for all samples and for the same-taxon subset. Of samples with both genes detected, 95% (112/118) were within the same taxon.

## Discussion

Genome-resolved resistome profiling in transplant recipients has typically been reported for small numbers of patients; building a dereplicated genome database for each of 84 patients and profiling all 436 samples allows acquisition of new gene-order pairings to be scored against each patient’s own pre-transplant baseline and, as here, carrier genomes to be compared across patients for the shared lineages that would signal transmission within a unit. We demonstrate that the post-transplant gut resistome is better described as a property of a small number of bacterial hosts than as an independent pool of genes. Patients who accumulated more new gene-order pairings were disproportionately allogeneic recipients with longer β-lactam and fluoroquinolone exposure, and they emerged from transplant carrying fewer taxa but a more diverse resistome. Where an exposure could be linked to a determinant, that determinant was already encoded in the genome of an organism that expanded under the exposure, its coverage rising and falling with that genome, with the exception of msr(D). Selection in this setting appears to act predominantly on the host lineage rather than on the resistance gene itself.

Read-based profiling of 233 HCT recipients showed resistome enrichment after broad-spectrum β-lactams(11) but could not establish which organisms carried those genes. Using MAG-based profiling and assigning each ARG to a host genome, we found Spearman correlations of at least 0.77 between gene and host genome coverage for 18 of 21 significant gene-species pairings; ARG acquisition appeared to coincide with first detection of the bacterial host, the remainder explained by host coverage below 1×. For example, intravenous vancomycin exposure was associated with expansion of enterococci carrying intrinsic glycopeptide resistance determinants instead of true acquisition. The two daptomycin-associated variants (liaR under vancomycin exposure and liaS under piperacillin–tazobactam or carbapenem exposure, both in *E.* faecium) are the more concerning observation, because mutations in the liaFSR system confer daptomycin non-susceptibility(18, 19) and daptomycin is a mainstay of treatment for vancomycin-resistant enterococcal infection. All nine carriers were enrolled at one center, and comparing their genomes places eight of them in a single *E. faecium* lineage, so the substitutions mark a lineage rather than nine separate selection events. The timing argues against transmission on the ward: the indistinguishable genomes come from transplants spread over two years, and almost none of those patients were inpatients together. Persistence of the lineage in the unit, with acquisition on separate admissions, is a possible explanation.

Diebold and colleagues similarly found clinically relevant determinants confined to a narrow set of taxa across geographically diverse populations, despite sitting on mobilizable plasmids(3). In contrast, Kent and colleagues, using bacterial Hi-C, found extensive within-person transfer of mobile resistance genes across taxa, at higher rates in immunocompromised patients receiving antibiotics(21). Transfer may be frequent while transconjugants rarely expand; our approach cannot detect a transfer that does not lead to expansion, so the two methods may sample different stages of the same process. msr(D) was a notable exception, its coverage spread across 11 Streptococcus species with per-host correlations from −0.54 to 0.87. Its near-equimolar co-detection with mef(A) in a common host taxon(21) is consistent with a MEGA-type element distributed across several streptococcal hosts and likely horizontal gene transfer of that element.

Several limitations bear on the generalizability of our findings. Binning assigns contigs to genomes by coverage and composition, risking that an ARG is placed in the wrong bin; we required ≥50% completeness, ≤10% contamination and observed breadth above half that expected, but chimeric bins cannot be excluded, and a mis-binned gene would reproduce the gene–host coverage correlation we report. Binning also recovers chromosomes far more reliably than plasmids and insertion sequences(13), and anything that fails assembly or our quality thresholds is not represented, so these findings describe only the MAG-recoverable resistome and are less sensitive than read-based profiling. Acquisition is defined by detection, so a gene-taxon pairing scored as acquired may have been present below threshold, although host coverage before acquisition was under 0.1× for every significant determinant (**Supplementary Figure S8**). Sampling was denser at Duke than at UNC (median 8 versus 4 samples per patient), and because acquisition is scored at first detection this most likely explains the higher proportion of high-acquirers at Duke, although acquisition rate did not correlate strongly with sample number (**Supplementary Figure S3B**). Cohort was a fixed effect in all coverage models and the stratified analyses agreed in direction at both sites (**Supplementary Figures S5-S7**), although transplant type and antibiotic exposure remain partly collinear with center.

In conclusion, the intestinal resistome is often described as a reservoir of mobile genes. We observed after transplantation that antibiotic exposure selected a small set of lineages and their accompanying resistance genes to expand over time. Resistome expansion and taxonomic expansion were, in this setting, often the same event. Resistance after HCT is therefore predominantly a property of how the gut community reassembles after conditioning and transplant; the factors governing that reassembly, including the depth of the microbiota injury and the exposure that sustains it, are where resistome expansion may be modifiable in order to reduce the threat of growing antimicrobial resistance.

## Methods

### Clinical cohorts and data collection

Samples for the study were obtained retrospectively from a stool biospecimen repository of patients undergoing allogeneic and autologous HCT at Duke University between 10^th^ February 2017 and 10^th^ March 2020 and at the University of North Carolina at Chapel Hill between 5^th^ October 2022 and 21^st^ November 2025. The study was approved by the Institutional Review Boards of Duke University (Duke IRB protocols #00032263, #00051024, and #00089697 under PI Dr. Anthony Sung) and the University of North Carolina at Chapel Hill (UNC IRB protocol #20-2371 under PI Dr. Tessa Andermann). Stools in the biorepository were collected at target pre-defined time points (pre-HCT (“PRE”), and days 0, 7, 14, 21, 28, 60, 90, 120, 180, and 365 after HCT). Patients were included if they provided at least one stool sample before and one after HCT; all qualifying stools were included, except those collected more than 100 days before or 400 days after transplant. All patients at both centers received standard antimicrobial prophylaxis with a fluoroquinolone (ciprofloxacin or levofloxacin), acyclovir or valacyclovir, fluconazole, and trimethoprim-sulfamethoxazole as previously described(8). Clinical metadata from the electronic medical record included date of transplantation, conditioning type, donor type, graft source, duration of hospitalization, and antimicrobial use(8). Engraftment was defined as an absolute neutrophil count ≥ 500 cells/mm³.

### Metagenomic Sequencing

Stool samples were aliquoted and DNA extracted at the UNC Microbiome Core using an optimized protocol based on the Qiagen PowerMicrobiome® DNA KF Kit: mechanical lysis with glass beads (Sigma, St. Louis, MO) in Qiagen MBL buffer (Valencia, CA), inhibitor removal with Qiagen IRS solution overnight at 4°C, and automated purification on the KingFisher™ Flex system with Qiagen ClearMag Beads, eluting in DNase-free water. Library preparation was performed using half reactions of the Illumina DNA Prep kit along with the Illumina UD indexes. Libraries were pooled at equimolar concentrations and sequenced at UNC’s High Throughput Sequencing Facility on a NovaSeq X (2 × 150 bp), targeting at least 50M reads per sample.

### Sequence Processing and Bioinformatics Analysis

Raw sequences were deduplicated with hts_SuperDeduper (htstream 1.4.1), trimmed with trim_galore (0.6.10) to remove adapters and bases with Phred score below 20, then mapped to the human reference genome (GRCh38) with bowtie2 (2.5.4); aligned reads were removed with samtools (1.21), retaining only non-human reads. Processed reads from each sample were assembled using SPAdes (4.0.0) with the --meta flag. Contigs shorter than 1000 bp were removed using BBMap (BBTools, 39.93) and the remaining contigs were binned using MetaBAT2 (2.12.1), MaxBin2 (2.2.7) and CONCOCT (1.1.0). Bins were consolidated with DASTool (1.1.7) to obtain metagenome-assembled genomes (MAGs), which were dereplicated per patient with dRep (3.5.0) at the default primary ANI threshold of 0.9 and a secondary threshold of 0.98. Dereplicating within rather than across patients preserves strain-level resolution and ensures each determinant is assigned to a genome recovered from that same patient. Of 24,581 MAGs assembled across the cohort, 11,562 met the quality thresholds of ≥50% completeness and ≤10% contamination (CheckM 1.2.3) and were carried forward to dereplication.

Patient-specific genome databases were annotated for taxonomy with GTDB-tk (2.4.0) and for antimicrobial resistance genes using RGI (6.0.3) and AMRFinder (4.2.5). Annotations from RGI were used preferentially if a gene was annotated by both RGI and AMRFinder. Annotations were only retained if identity was at least 70% and at least 50% of the reference sequence was covered. RGI annotations from the protein variant and protein overexpression models indicate resistance-conferring mutations rather than genes. Gene annotations were standardized in R (4.5.2) and taxonomic suffixes removed from RGI names to shorten them. Genes were classified as dual-drug resistant (DDR) if they conferred resistance to 2 classes of antibiotics and multi-drug resistant (MDR) if they conferred resistance to 3 or more different classes of antibiotics. Species names follow GTDB nomenclature throughout.

Strain-resolved profiling was performed using InStrain (1.10.0). Reads from each sample were mapped to that patient’s genome database with bowtie2 (2.5.4) and samtools (1.21), and the sorted, indexed alignments passed to InStrain profile with --database_mode and a default minimum coverage threshold of 5, generating coverage and breadth at gene, scaffold and genome levels. Genomes were retained only if observed breadth exceeded half the expected breadth, that anticipated if reads were evenly distributed across the genome. Genes were included only if they lay within a genome passing this filter and met coverage ≥1× and breadth ≥0.1. Gene and genome coverage were normalized by sequencing depth as coverage per million reads: (coverage / processed read count) × 10⁶. AMR gene annotations were matched to taxonomic assignments through shared scaffold identifiers, linking every retained gene to its genome. Throughout, “host taxon” refers to the MAG on which a given ARG was assembled, and “host-taxon coverage” to the genome-level coverage of that MAG in the sample in question.

## Data analysis

### Cohort level descriptive metrics

Stool samples were binned by sampling day relative to transplant, and Shannon diversity calculated per patient within each bin at the taxonomic and resistome levels. Alpha diversity was modeled by bin using linear mixed-effects models (lme4::lmer) with patient as a random intercept. Overall bin effect significance was assessed by likelihood ratio test against a null (intercept-only) model, both fit by maximum likelihood. Pairwise comparisons of each bin versus PRE were computed via estimated marginal means (emmeans, trt.vs.ctrl), with Benjamini-Hochberg (BH) correction for multiple comparisons.

Beta-diversity was calculated as Bray-Curtis dissimilarity (vegan::vegdist) from each patient’s PRE sample. Composition at each timepoint was compared with PRE by paired PERMANOVA (vegan::adonis2), including only patients with samples at both timepoints and restricting permutations within patient. Differences in dispersion were assessed with vegan::betadisper. P-values were adjusted using the Benjamini-Hochberg method.

#### Comparing high and low ARG acquisition

Cross-patient analyses of gene–taxon pairings were performed at the order level: per-patient dereplication yields a genome database unique to each patient, so species- and genus-level labels recur in too few patients for cross-patient comparison, whereas order-level labels are shared widely enough for a gene–taxon unit to be observed in the multiple patients the analyses below require. Species-level attribution was retained for within-patient analyses (**Figure 5C-E**, **Figure 6B**). Each resistance gene was assigned order-level taxonomy from the MAG on which it was located, generating gene-order combinations. For each patient, a gene-order combination was classified as "acquired" if it was absent in the PRE sample but detected in a subsequent sample, considering only the first detection event. Patient acquisition rate was the number of acquisition events normalized by total processed reads, and patients were classified as high or low acquirers by the cohort median. Because this definition rests on detection, “acquisition” throughout denotes the first detection of a gene-order pairing and does not exclude carriage below the coverage and breadth thresholds at earlier timepoints.

Clinical characteristics were compared between high and low acquirers. HCT type and antibiotic class exposure (presence/absence) were compared by Fisher’s exact test; cumulative exposure duration per class — the total days on which any agent of that class was given, with unexposed patients contributing zero — by Wilcoxon rank-sum test, both with BH correction across classes.

Shannon diversity and richness were calculated at both taxonomic and resistome levels. These indices were compared between groups over time using linear mixed-effects models (nlme::lme) with Shannon index or richness as the outcome, days relative to transplant, acquisition group, and their interaction as fixed effects, and a random intercept per patient; the group main effect and group × time interaction were evaluated from model coefficients.

### Cohort effects and center-stratified sensitivity analyses

The Duke and UNC cohorts differed in age, transplant type, engraftment timing, sampling density and accrual period (**Table 1**). Cohort was therefore included as a fixed effect in every linear mixed-effects model of gene coverage (below). The distribution of acquisition groups across the two centers was compared by Fisher’s exact test. To assess whether the pooled findings were driven by a single center, the clinical comparisons (**Figure 3**), diversity trajectory models (**Figure 4**) and exposure enrichment analyses (**Figure 5A, B**) were repeated within each cohort using the same specifications, except that cohort was dropped as a fixed effect and BH correction applied within cohort (**Supplementary Figures S5-S7**). Because splitting reduces the patients contributing to each comparison, these are reported as tests of directional consistency rather than independent replications.

#### Modeling the effect of antibiotics on newly detected gene-order pairings

Power was calculated per exposure category across assumed acquisition rates (10-40% exposed vs 5% unexposed) using two-proportion tests for unequal sample sizes (α = 0.05, two-sided), with categories flagged as underpowered, marginal or adequate at power thresholds of 0.50 and 0.80. For antibiotic classes with adequate statistical power, a ratio of gene acquisition was compared between exposed and unexposed patients using Fisher’s exact tests.

Glycopeptides, anaerobically active β-lactams (piperacillin–tazobactam and carbapenems) and cefepime had sufficient power (**Supplementary Figure S4B**); β-lactams as a class were given to 77 of 84 patients, so the remaining non-carbapenem agents without appreciable anti-anaerobic activity could not be evaluated separately. Glycopeptides were further limited to vancomycin administered intravenously (IV). Oral vancomycin was excluded rather than retained as a comparator because it is given for a different indication, is minimally absorbed and reaches far higher intraluminal concentrations; the comparison therefore estimates the effect of systemic vancomycin exposure and not of the intravenous route relative to the oral route. Exposure was defined as a course of the relevant class started within 30 days of transplant, whether or not it continued beyond that point; courses beginning after day 30 were not counted, because acquisition is scored at first detection and a course that starts later cannot account for an acquisition that preceded it. Acquisition was assessed in stool samples collected up to day 100, since acquisitions detected after that point are difficult to attribute to an exposure early in the transplant course. Patients who received oral vancomycin were excluded from that comparison rather than counted as unexposed. Patients exposed to the relevant class before collection of the PRE sample were also excluded, as were patients already carrying the gene in the PRE sample, who are not at risk for acquisition. Per-patient exclusions for the liaR and liaS comparisons are given in Supplementary Table S1. After these exclusions, 24 exposed and 48 unexposed patients were compared for intravenous vancomycin, and 19 exposed and 63 unexposed patients for piperacillin–tazobactam/carbapenem.

Gene acquisition ratio was calculated as the number of patients acquiring a gene-order combination divided by the number of at-risk patients (those lacking the gene pre-HCT, or “PRE”), restricted to gene-order combinations with ≥5 total acquisition events (n = 129 for IV vancomycin and n = 135 for piperacillin–tazobactam/carbapenem comparisons). Odds ratios and BH-adjusted p-values were calculated per gene-order unit, with significant units (adjusted p < 0.05) classified by direction of effect. To evaluate whether gene acquisition was tied to taxon acquisition, coverage of significant genes was correlated with that of their host MAGs. The timepoint of each gene acquisition event was also compared to the timepoint of first detection of its host taxon to determine whether the gene was acquired with its respective taxon or acquired into a pre-existing taxon, and the host-taxon coverage at the preceding timepoint was recorded for events in which the host taxon had been detected earlier (**Supplementary Figure S8**).

#### Cross-patient comparison of carrier genomes

The *E. faecium* genome first recovered from each liaR or liaS variant carrier was compared with those of the other carriers by average nucleotide identity (skani(22)); rows and columns of the matrix were ordered by average-linkage clustering on 100 − ANI. Admission and discharge dates were compared, two patients were counted as overlapping for each calendar day on which both were inpatients, and the association between pairwise ANI and days of overlap was tested by Spearman correlation across all 36 carrier pairs.

#### Modeling the impact of antibiotics on ARGs

Gene coverage trajectories were modeled with linear mixed models. To account for varying durations of antibiotic effect, exposure windows of 7, 14, 30 and 60 days were defined; stool samples collected within a window were considered exposed, and exposure was quantified as the number of days of administration falling within that window.

Analyses were restricted to gene-order combinations detected in the patient’s PRE sample and detected again after transplant, so that these models describe change in the coverage of resistance genes a patient already carried rather than acquisition of new gene-order pairings, which is the subject of the Fisher’s exact analyses above. For each such gene-order combination and exposure window, linear mixed-effects models (nlme::lme, REML) were fit, among samples in which the gene was detected (normalized coverage > 0), with log-transformed normalized coverage as the outcome, antibiotic exposure duration(s), sample day, clinical group (autologous, allogeneic with GVHD and allogeneic without GVHD), and cohort (Duke vs UNC) as fixed effects, and patient as a random intercept. Models required detection in ≥25% of patients and an exposed:unexposed ratio ≥0.20 for each antibiotic fixed effect; non-convergent models were excluded. P-values for antibiotic exposure terms were BH-adjusted within each term and exposure-window combination across all gene-order units tested, and significant combinations visualized on forest plots stratified by window and antibiotic class. Coverage of significant genes was again correlated with that of their host MAGs.

## Author contributions

TMA and PL conceived and designed the study. PL performed the analysis, with additional analytical contributions from TMA, LZ, AAS and AAF. TMA and PL wrote the manuscript. All authors (TMA, PL, LZ, AAS, SA, LH, ATB, NJC, AAF and ADS) reviewed and edited the manuscript and approved the submitted version.

## Data and code availability

Shotgun metagenomic sequencing reads, with human reads removed, are available in the NCBI Sequence Read Archive. Reads from 231 UNC and 8 Duke stool samples are under BioProject PRJNA1545898, and reads from the remaining 197 Duke stool samples are under BioProject PRJNA1306109. Metagenome-assembled genomes and patient-specific genome databases are available upon request. Code is available at: https://github.com/TAndermannLab/BMT_Instrain_analysis

